# Mutation-agnostic *HBB* replacement and erythroid selection drive functional correction of β-hemoglobinopathies

**DOI:** 10.64898/2026.12.12.773461

**Authors:** Nowah Afangbedji, Hansen Tao, Ishaan Vaswani, Ludwig Schmiderer, Dick Nchang, Kimberly Alvarado, Norman F. Russkamp, Freja K. Ekman, Sridhar Selvaraj, Matthew Porteus

## Abstract

β-Hemoglobinopathies, which affect nearly 10 million people worldwide, pose two requirements for curative gene therapy at once: it must work across hundreds of distinct *HBB* genotypes, and it must deliver a therapeutically meaningful fraction of corrected red cells despite finite collection yields and loss of corrected alleles after engraftment. Here we address both requirements with a mutation-agnostic approach that integrates a hybrid β-globin cassette (HybHBB; *HBB* exons 1–3 with heterologous γ-globin introns) at the endogenous *HBB* locus, coupled to a truncated erythropoietin receptor (tEPOR) that confers an erythroid-selective growth advantage on edited cells. Both donors were delivered to human CD34+ hematopoietic stem and progenitor cells (HSPCs) by CRISPR-Cas9 and AAV6-mediated homology-directed repair (HDR). HybHBB-tEPOR conferred an erythroid expansion advantage that enriched edited alleles during differentiation, increasing HDR frequencies from 28.8% to 60.0% at a multiplicity of infection (MOI) of 2,500 (2.1-fold; P = 0.005). Importantly, enrichment was greatest at low vector doses: at MOI 300, a dose associated with reduced p53 stress-response activation, corrected alleles rose from 19.5% to 51.0% (2.8-fold), matching correction at an 8-fold higher dose. Edited HSPCs retained colony-forming capacity and supported multilineage human hematopoiesis 17 weeks after transplantation into immunodeficient mice, with replacement alleles at 51% and 40% in bone marrow (93% and 83% of infused levels). In patient-derived HSPCs spanning three distinct β-thalassemia genotypes, HybHBB increased adult hemoglobin (HbA) from 2–8% to as high as 82%. Mutation-agnostic *HBB* replacement coupled to erythroid selection thus provides a scalable, genotype-independent therapeutic strategy for both SCD and β-thalassemia.

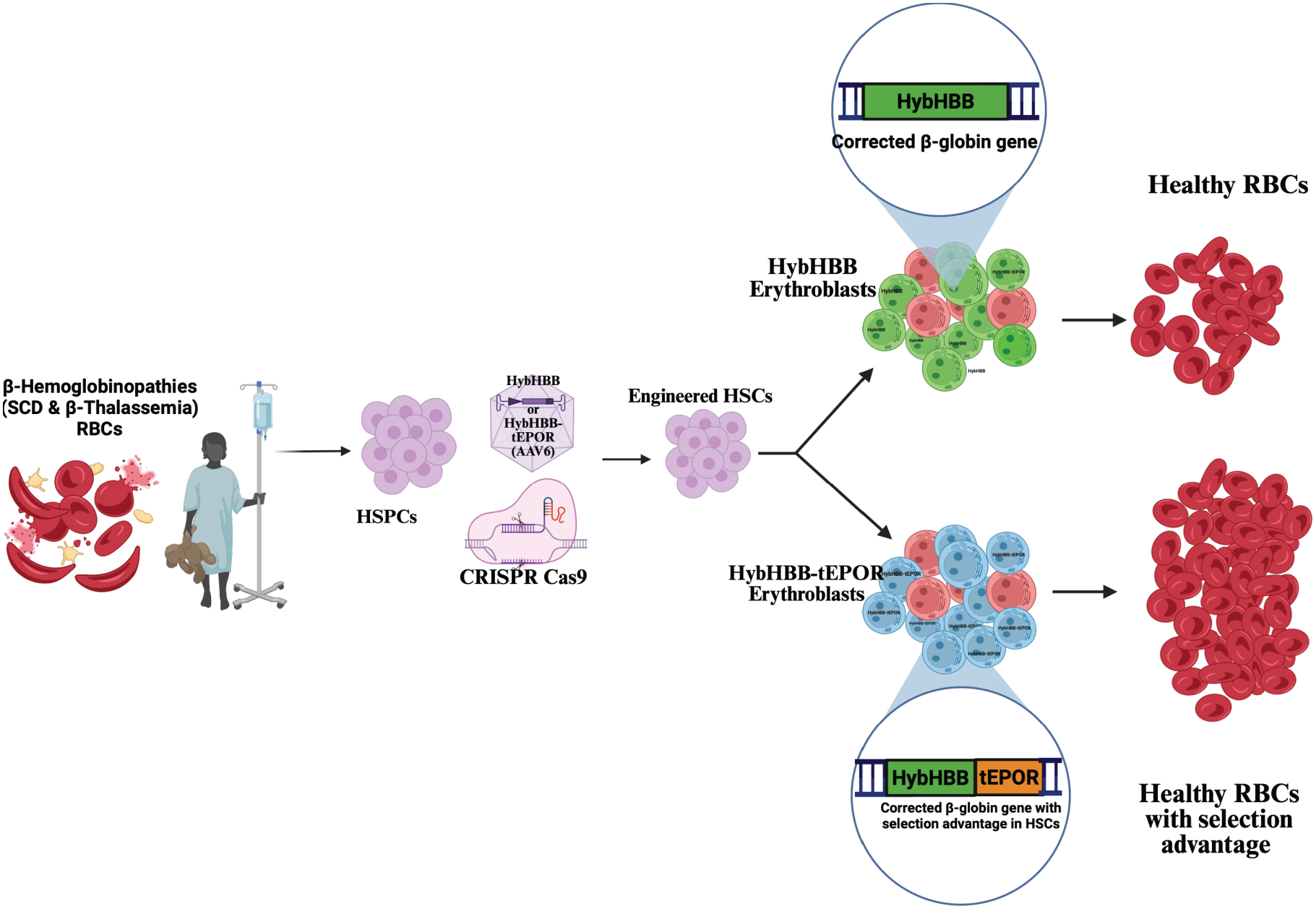

**Visual abstract:** Mutation-agnostic *HBB* replacement coupled to erythroid-selective expansion. CD34+ HSPCs from patients with SCD or β-thalassemia are edited with CRISPR-Cas9 and an AAV6 donor carrying HybHBB or HybHBB-tEPOR. Both donors restore β-globin expression from the endogenous *HBB* locus; HybHBB-tEPOR additionally confers an erythropoietin-dependent selective advantage, increasing the proportion of corrected erythroid progeny.

## Introduction

SCD and β-thalassemia cause substantial morbidity and premature mortality worldwide. In 2021, an estimated 7.74 million people were living with SCD, with a modeled mortality burden of 376,000 deaths.^1^ These disorders arise from changes in the structure or production of β-globin. A single *HBB* variant that produces HbS provides a common target for direct correction in SCD,^2^ whereas hundreds of pathogenic variants distributed across *HBB* can reduce or abolish β-globin expression in β-thalassemia.^3^ Replacing the affected gene offers a way to address this genetic diversity while restoring β-globin expression from its endogenous locus.^4,5^

Autologous hematopoietic stem and progenitor cell (HSPC) gene therapies offer a potentially curative alternative to allogeneic transplantation, and lentiviral gene addition and CRISPR-Cas9–based fetal hemoglobin induction have shown clinical efficacy in SCD and β-thalassemia.^6–8^ However, durable benefit depends on the engraftment of genetically modified long-term hematopoietic stem cells (HSCs) that sustain sufficient production of functional erythrocytes. For strategies that replace *HBB*, this requires both adequate gene replacement in repopulating HSCs and sufficient β-globin expression in their erythroid progeny.^4^

Cell collection and manufacturing can limit the number of modified HSCs available for transplantation. In SCD, mobilized CD34+ cell yields vary considerably between patients, and repeated mobilization and apheresis procedures are common. Leonard et al. reported a median yield of 4.0 × 10⁶ CD34+ cells per kilogram after up to two collection cycles in patients with SCD, with lower yields associated with greater disease severity.^9^ Cell losses during processing and incomplete genetic modification further constrain the final product. Consequently, a cell dose sufficient for hematopoietic recovery does not necessarily contain enough therapeutically modified HSCs to correct the disease phenotype.^9^

Homology-directed repair (HDR) enables precise *HBB* replacement, but its efficiency in bulk HSPCs does not directly establish the frequency of replacement in long-term repopulating HSCs. Limited HDR activity in primitive HSCs and editing-induced DNA damage responses can restrict the yield and engraftment of precisely edited cells.^10,11^ In a recent *HBB* replacement study, approximately 34% ex vivo HDR fell to approximately 15% of alleles after xenotransplantation.^4^ Efforts to increase HDR must also preserve HSC function, because editing conditions that increase DNA damage responses can impair engraftment.^11^

Increasing the erythroid contribution of corrected cells could complement improvements in gene replacement efficiency. A naturally occurring truncated erythropoietin receptor (tEPOR) increases sensitivity to erythropoietin (EPO) and can confer a selective advantage during erythroid differentiation. Luna et al demonstrated that tEPOR enhanced erythropoietic output and enriched cells carrying an *HBB* transgene inserted at the *HBA1* locus.^12^ Chu et al subsequently coupled tEPOR to α-globin insertion at the *HBB* locus in HSPCs from patients with α-thalassemia.^13^ These studies establish a rationale for linking globin restoration to selective erythroid expansion. They also raise the question of whether tEPOR can increase the contribution of cells carrying a replacement β-globin gene at the endogenous *HBB* locus to adult hemoglobin production.

Here, we built on this replacement architecture to generate HybHBB, a CRISPR-Cas9 and adeno-associated virus serotype 6 (AAV6) donor in which codon-diverged *HBB* exons are spliced to heterologous γ-globin introns, addressing diverse β-hemoglobinopathy genotypes. We coupled this replacement strategy to tEPOR-driven erythroid selection (HybHBB-tEPOR) and show that edited erythroid progeny are selectively enriched during differentiation, yielding greater adult hemoglobin output per unit of gene replacement achieved in HSPCs.

## Methods

### Study design and approvals

Human CD34+ HSPCs were obtained from the Stanford Binns Cord Blood Program. All animal procedures were performed under IACUC protocol 25065, approved by the Stanford Administrative Panel on Laboratory Animal Care (APLAC), SCRO 401.

### CD34+ HSPC culture

Purified human CD34+ HSPCs were cultured in StemSpan SFEM II medium (STEMCELL Technologies) supplemented with a cytokine cocktail (PeproTech) consisting of stem cell factor (SCF, 100 ng/mL), thrombopoietin (100 ng/mL), penicillin-streptomycin (100 U/mL penicillin, 100 µg/mL streptomycin), interleukin-6 (IL-6, 100 ng/mL), and UM171 (35 nM).^14^ Cells were seeded at 0.25 × 10⁶ cells/mL and maintained at 37 °C, 5% O₂, and 5% CO₂.

### CRISPR-Cas9 RNP assembly and electroporation

Ribonucleoproteins (RNPs) were assembled by complexing 3.2 µg of guide RNA with 6 µg of Cas9 protein, Aldeveron (molar ratio 1:2.5) for 20–30 minutes at room temperature. RNPs were added to CD34+ cells resuspended in P3 buffer (Lonza), in the presence or absence of 10 µM of the HDR enhancer i53, (IDT)and electroporated on a Lonza 4D-Nucleofector (V4XP-3032) using program DZ-100.

Electroporated cells were plated at 0.25–0.5 × 10⁶ cells/mL in the growth medium described above. For conditions requiring AAV6, vector was added to the medium at a single multiplicity of infection (MOI) per condition of 300, 625, or 2,500 vector genomes (vg) per cell. After 24 hours in the hypoxic incubator, cells were replated in fresh medium to remove residual AAV6. Throughout, Mock denotes unedited cells; RNP denotes cells electroporated with Cas9 ribonucleoprotein (Cas9 protein and guide RNA) without an AAV6 donor; and HybHBB and HybHBB-tEPOR denote cells electroporated with RNP followed by the corresponding AAV6 donor.

Recombinant HybHBB and HybHBB-tEPOR donor cassettes (Figure 1) were cloned into a pAAV-MCS plasmid (Agilent Technologies) carrying AAV2-derived inverted terminal repeats. AAV6 vectors were produced in house or purchased from PackGene Biotech, and titers were determined by ddPCR as vector genomes per microliter. Full cloning, transfection, and purification details are provided in Supplemental Methods.

**Figure 1.**
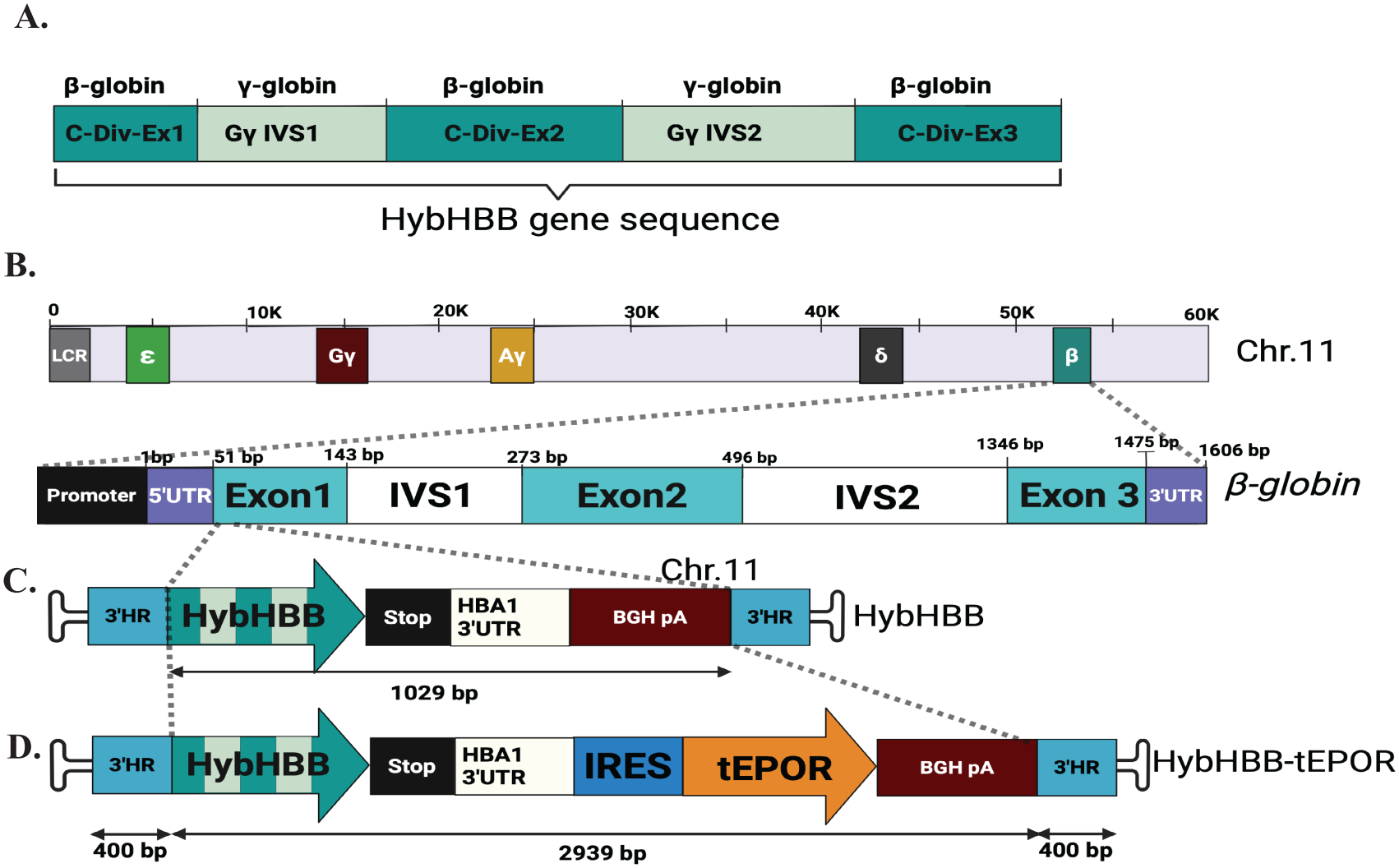
Mutation-agnostic *HBB* replacement with the HybHBB and HybHBB-tEPOR donors. (A) HybHBB cassette combining β-globin exons (C-Div-Ex1–3) with heterologous γ-globin introns (Gγ IVS1 and IVS2). (B) Position of *HBB* on chromosome 11 (top) and organization of the β-globin gene with nucleotide positions (bottom). (C) HybHBB AAV6 donor cassette (1,029-bp insert). (D) HybHBB-tEPOR AAV6 donor cassette (2,939-bp insert), in which an internal ribosome entry site couples tEPOR to HybHBB. Both donors are flanked by 400-bp homology regions (HR) and AAV inverted terminal repeats. Schematics are not to scale. IRES, internal ribosome entry site; tEPOR, truncated erythropoietin receptor; BGH pA, bovine growth hormone polyadenylation signal.

### Indel analysis

To quantify indels, the region surrounding the sgRNA cut site at the *HBB* locus was amplified by PCR (primers in Supplemental Table 1). Products were separated on a 2% (w/v) agarose gel and purified with the GeneJET Gel Extraction Kit (Thermo Fisher Scientific). Sanger sequencing of the purified products was performed by GENEWIZ (Azenta Life Sciences) with a separate sequencing primer. Sequencing files were analyzed with the Inference of CRISPR Edits (ICE) tool (EditCo Bio) relative to a mock, unedited sample.^15^

### HDR knock-in analysis

Knock-in alleles were quantified by ddPCR using in-out primers and a probe specific (IDT) to the HybHBB cassette, which is shared by both constructs and therefore reports knock-in of both HybHBB and HybHBB-tEPOR (Supplemental Table 1). Human *CCRL2* and mouse *Rpp30* served as internal reference genes for quantification of human and mouse genomic DNA, respectively. Reactions were prepared and droplets generated with the QX600 AutoDG Droplet Digital PCR System (Bio-Rad). Cycling conditions were 95 °C for 10 minutes (1 °C/s ramp); 60 cycles of 94 °C for 30 seconds (1 °C/s ramp), 59.1 °C for 30 seconds, and 72 °C for 2 minutes (1 °C/s ramp); and a final step of 98 °C for 10 minutes. Droplets were read on the QX600 Droplet Reader (Bio-Rad) and analyzed in QuantaSoft software according to the manufacturer’s instructions.

### HPLC analysis of hemoglobin variants

Hemoglobin species were resolved by cation-exchange HPLC on a PolyCAT A column (PolyLC), assigned by comparison of retention times with an AFSC hemoglobin control (Trinity Biotech), and quantified as the peak area of each species expressed as a percentage of the total integrated hemoglobin peak area. Full sample preparation and chromatography conditions are provided in Supplemental Methods.

Total hemoglobin quantification was performed as described in Supplemental Methods.

### Colony-forming unit (CFU) assay

HSPCs were plated at 500 cells per well in SmartDish 6-well plates (STEMCELL Technologies) containing MethoCult H4434 Classic (STEMCELL Technologies). After 14 days, wells were imaged with the STEMvision Hematopoietic Colony Counter (STEMCELL Technologies). Colonies were counted and scored, with manual correction, as CFU-GEMM (granulocyte, erythroid, macrophage, megakaryocyte), CFU-GM (granulocyte, macrophage), BFU-E (burst-forming unit–erythroid), and CFU-E (colony-forming unit–erythroid).

### NBSGW transplantation and engraftment analysis

A total of 15 NBSGW mice (7 male and 8 female; NOD.Cg-*Kit*^W-41J^ *Tyr*^+^ *Prkdc*^scid^ *Il2rg*^tm1Wjl^/ThomJ) were purchased from The Jackson Laboratory and housed in the Stanford University barrier facility. At 8 weeks of age, mice were sublethally irradiated (1 Gy) and, approximately 18 hours later, transplanted with human CD34+ HSPCs by tail-vein injection at 250,000 cells per mouse. Mice were assigned to Mock, HybHBB, or HybHBB-tEPOR, five per condition. Two Mock mice died during the experiment and were excluded, leaving n = 3, 5, and 5 for engraftment analysis. At 17 weeks after transplantation, mice were euthanized and bone marrow, spleen, and peripheral blood were collected. Samples were treated with RBC lysis buffer and filtered before flow cytometry. Cells were Fc-blocked and stained for 30 minutes with the antibodies in Supplemental Table 2. In parallel, bone marrow cells were cultured and differentiated into RBCs, and ddPCR was used to measure HDR editing frequencies and human/mouse molecular chimerism.

### Statistical analysis

Data graphing and statistical analysis were performed in GraphPad Prism v11.1. Unless stated otherwise, n denotes independent editing experiments performed with independent cord blood donors, and data are presented as mean ± SD. Day 11/day 4 HDR enrichment ratios within each construct and AAV6 dose were compared by paired two-tailed t tests on log10-transformed values. Day-14 fold expansion (Table 1) and day 11/day 4 HDR enrichment ratios (Table 2) were log10-transformed and are reported as geometric means with 95% CIs. HybHBB-tEPOR was compared with each other construct (Mock, RNP, and HybHBB) separately in each medium by unpaired two-tailed Welch t tests, with independent experiments as the unit of analysis (n = 3 per construct and medium). P values were adjusted for the three comparisons within each medium using the Holm method. A P value < 0.05 was considered significant (ns, P > 0.05; *P < 0.05; **P < 0.01; ***P < 0.001).

**Table 1.**
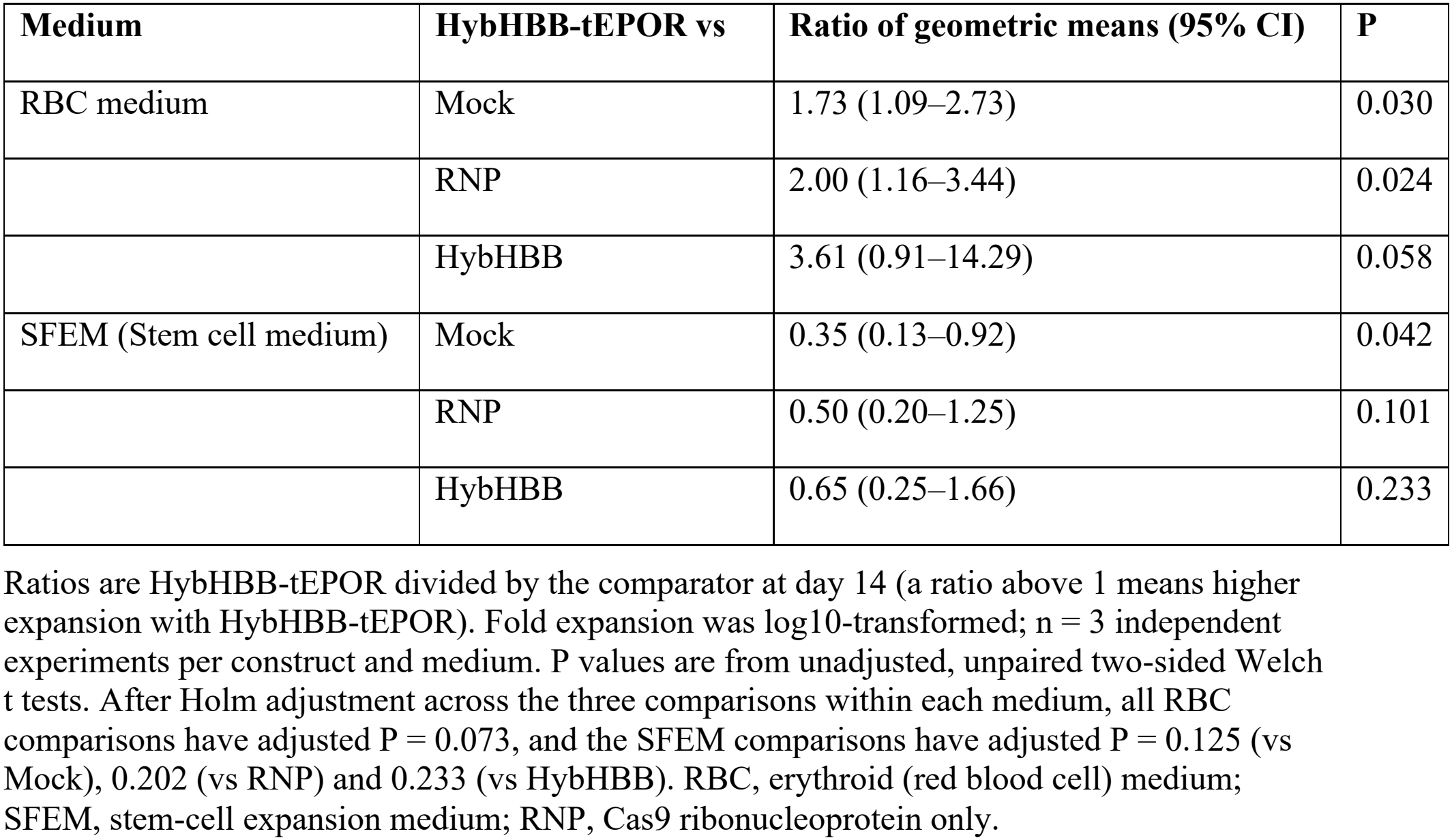
Day-14 fold expansion of HybHBB-tEPOR relative to each comparator.

**Table 2.** HDR allele frequencies and fold enrichment during erythroid differentiation across AAV6 doses.

| **AAV6 MOI** | **Construct** | **n** | **Day 4** | **Day 7** | **Day 11** | **Fold enrichment (95% CI)** | **P** |
|---|---|---|---|---|---|---|---|
| 2,500 | HybHBB | 4 | 34.5 ± 5.3 | 44.6 ± 4.5 | 43.2 ± 5.4 | 1.26 (1.13–1.40) | 0.027 |
| 2,500 | HybHBB-tEPOR | 4 | 28.8 ± 6.0 | 53.0 ± 5.6 | 60.0 ± 10.5 | 2.10 (1.77–2.48) | 0.005 |
| 625 | HybHBB | 3 | 40.5 ± 10.2 | 50.6 ± 10.7 | 48.0 ± 8.9 | 1.20 (0.98–1.48) | 0.188 |
| 625 | HybHBB-tEPOR | 3 | 35.8 ± 16.3 | 52.4 ± 13.2 | 58.8 ± 5.2 | 1.79 (0.56–5.74) | 0.188 |
| 300 | HybHBB | 5 | 22.3 ± 4.3 | 26.8 ± 4.3 | 25.2 ± 2.0 | 1.14 (0.98–1.33) | 0.188 |
| 300 | HybHBB-tEPOR | 5 | 19.5 ± 7.8 | 41.0 ± 3.9 | 51.0 ± 4.2 | 2.77 (1.81–4.23) | 0.013 |

Day 4, day 7, and day 11 columns give HDR allele frequencies (%) measured by ddPCR in erythroid (RBC) differentiation medium, as mean ± SD of n independent cord blood donors. Fold enrichment is the geometric mean of per-donor day 11/day 4 ratios with 95% CI. P values are from paired two-tailed t tests on log10-transformed ratios, adjusted across the six comparisons by the Holm method. Mock and RNP-only controls had no detectable HDR at any dose or time point. At MOI 300, day 7 values are from 4 of the 5 donors. MOI, multiplicity of infection (vector genomes per cell).

## Results

### HybHBB and HybHBB-tEPOR enable mutation-agnostic *HBB* replacement

To replace *HBB* irrespective of the underlying mutation, we assembled HybHBB, a hybrid β-globin cassette that combines codon-diverged *HBB* exons with heterologous γ-globin introns as previously described,^4^ (IVS1 and IVS2; Figure 1A). We used CRISPR-Cas9 to cut within the endogenous *HBB* locus at Exon 1 and delivered the cassette as an AAV6 donor with 400-bp homology arms so that integration places HybHBB, followed by a stop codon, *HBA1* 3′ untranslated region, and bovine growth hormone polyadenylation signal, under the control of the endogenous locus (Figure 1B-C). In HybHBB-tEPOR, an internal ribosome entry site couples the cassette to tEPOR, so that tEPOR is co-expressed with HybHBB from the same transcript (2,939-bp insert compared with 1,029 bp for HybHBB alone; Figure 1C).

### EPO-dependent enrichment of HybHBB-tEPOR–edited cells

At an MOI of 2,500 vg/cell, HDR frequencies measured at day 4 after editing were 39% for HybHBB and 27% for HybHBB-tEPOR (Figure 2A). These frequencies were maintained through 11 days in SFEM stem cell medium, with 43% and 35% at day 7 and 41% and 32% at day 11 (Figure 2B-C). When engineered cells were instead cultured in EPO-containing medium for RBC differentiation, HDR in HybHBB-tEPOR cultures rose from 28.8% ± 6.0% at day 4 to 60.0% ± 10.5% at day 11, whereas HybHBB remained at a similar level (34.5% ± 5.3% and 43.2% ± 5.4%), a geometric mean enrichment of 2.10-fold (95% CI, 1.77-2.48; P = 0.005) that demonstrates EPO-dependent selection of HybHBB-tEPOR–edited cells (Figure 2D-F; Supplemental Figure 1, Table 2).

**Figure 2.**
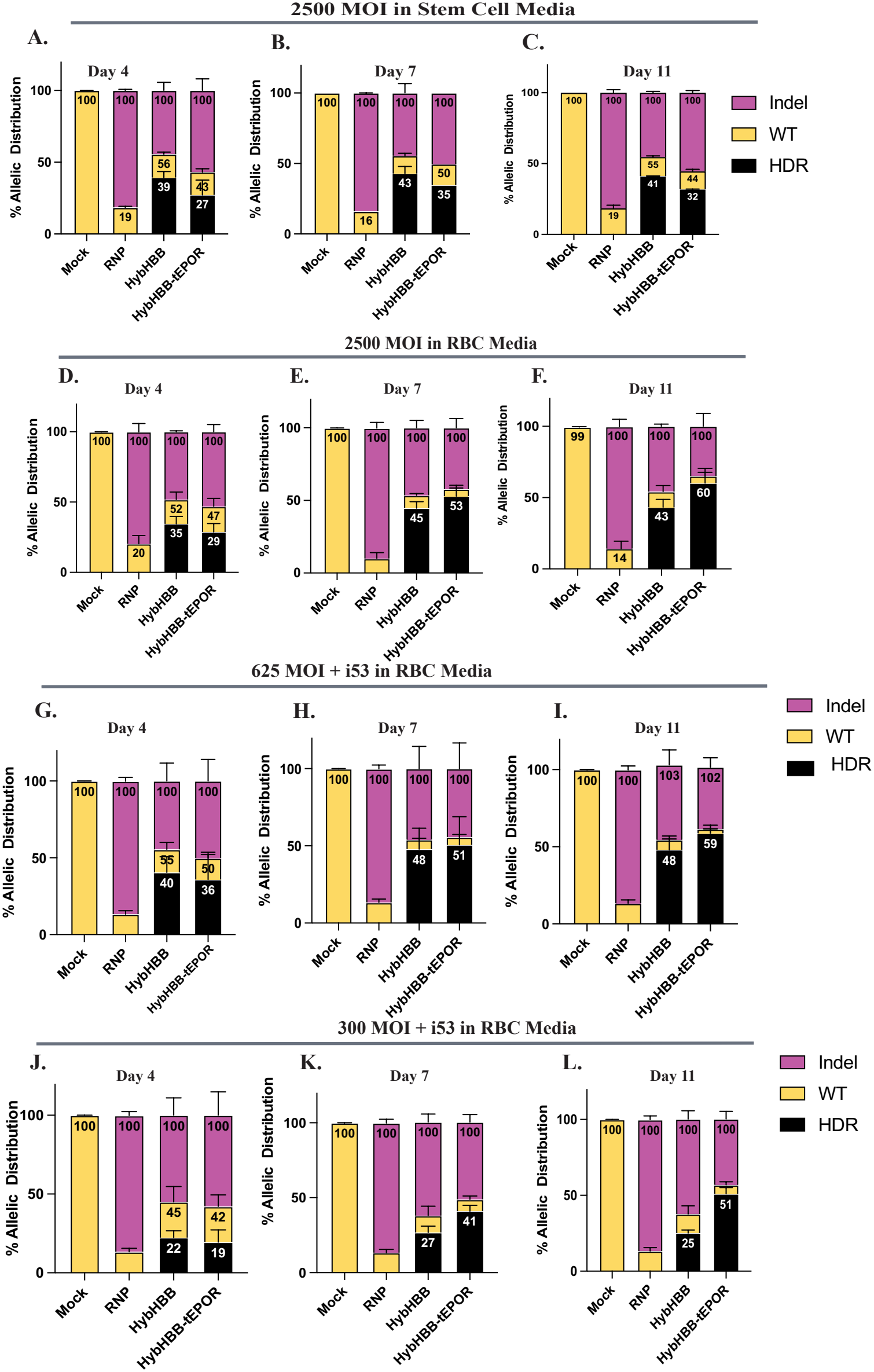
HDR-mediated knock-in of HybHBB and HybHBB-tEPOR at the *HBB* locus. Stacked bars show allelic distribution (indel, wild-type [WT], and HDR) in Mock, RNP-only, HybHBB, and HybHBB-tEPOR conditions at days 4, 7, and 11 after editing. (A-C) MOI 2,500 in SFEM stem cell medium. (D-F) MOI 2,500 in RBC differentiation medium. (G-I) MOI 625 with 10 µM of the HDR enhancer i53 in RBC medium. (J-L) MOI 300 with 10 µM i53 in RBC medium. Data are mean ± SD of 4 (MOI 2,500), 3 (MOI 625), and 5 (MOI 300) independent cord blood donors. Day 11/day 4 enrichment ratios were compared by paired two-tailed t tests on log10-transformed values with Holm correction (Table 2).

### HybHBB-tEPOR confers an erythroid expansion advantage

Under erythroid differentiation conditions, HybHBB-tEPOR cultures showed the greatest total expansion (total fold expansion at day 14: Mock, 1.3 × 10⁴; RNP, 1.1 × 10⁴; HybHBB, 0.7 × 10⁴; HybHBB-tEPOR, 2.2 × 10⁴; Figure 3A). Relative to each comparator, the ratio of geometric mean expansion was 1.73 (95% CI, 1.09-2.73; P = 0.030) versus Mock, 2.00 (95% CI, 1.16-3.44; P = 0.024) versus RNP, and 3.61 (95% CI, 0.91-14.29; P = 0.058) versus HybHBB (Table 1). In contrast, HybHBB-tEPOR cultures showed no expansion advantage in SFEM medium without EPO (Figure 3B; Table 1; Supplemental Figure 2), consistent with an EPO-dependent mechanism.

**Figure 3.**
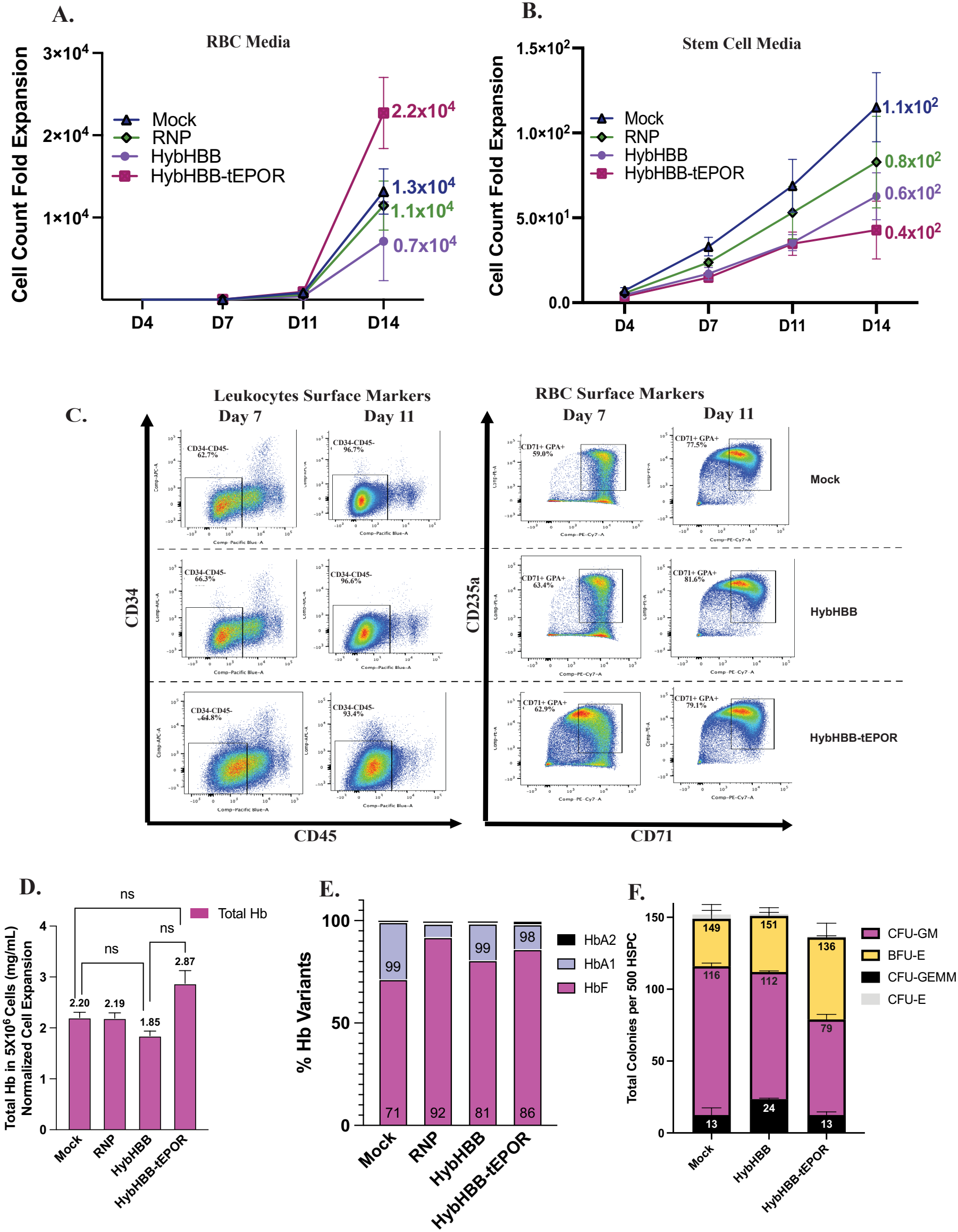
HybHBB-tEPOR confers an EPO-dependent erythroid expansion advantage and increases hemoglobin production while preserving colony-forming capacity. (A) Cell-count fold expansion in RBC differentiation medium (days 4-14). (B) Cell-count fold expansion in SFEM stem cell medium over the same interval. (C) Representative flow cytometry plots of leukocyte (CD34, CD45) and erythroid (CD71, CD235a) surface markers at days 7 and 11 of erythroid differentiation, with the proportion of GPA (CD235a)+CD71+ cells among CD34−CD45− cells quantified at right. (D) Total hemoglobin per 5 × 10⁶ cells, normalized to cell expansion. (E) Hemoglobin variants (HbA1, HbF, HbA2) by HPLC. (F) Colony-forming units per 500 HSPCs, scored as CFU-GEMM, CFU-GM, BFU-E, and CFU-E.

### HDR enrichment is greatest at low AAV6 doses

High AAV6 doses are associated with p53-mediated stress responses in HSPCs.^11^ We therefore tested lower vector doses (MOI 300–625), with 10 µM of the HDR enhancer i53. Enrichment of HybHBB-tEPOR–edited alleles persisted at reduced vector doses and was greatest at the lowest dose tested. HDR frequencies rose from 35.8% ± 16.3% at day 4 to 58.8% ± 5.2% at day 11 at MOI 625 (1.79-fold; 95% CI, 0.56-5.74; P = 0.188) and from 19.5% ± 7.8% to 51.0% ± 4.2% at MOI 300 (2.77-fold; 95% CI, 1.81-4.23; P = 0.013), compared with 2.10-fold (95% CI, 1.77-2.48; P = 0.005) at MOI 2,500 (Figure 2G-L; Table 2). At MOI 300, HDR frequencies in HybHBB-tEPOR cultures exceeded those in the paired HybHBB cultures by 25.8 percentage points at day 11 (P = 0.0001) despite starting 2.8 percentage points lower at day 4 (Table 2). These doses were associated with reduced p53 stress-response activation: p21 mRNA induction 24 hours after editing fell from 2.4-fold (HybHBB) and 3.0-fold (HybHBB-tEPOR) at MOI 2,500 to 1.3-fold and 1.1-fold at MOI 300 (Supplemental Figure 3).

### Cell engineering preserved erythroid maturation and hemoglobin composition

To evaluate erythroid differentiation of cells derived from engineered HSPCs, we measured the proportion of GPA+CD71+ cells among CD34−CD45− cells at days 7 and 11. Leukocyte surface marker expression decreased between day 7 and day 11, with a concomitant increase in the erythroid markers GPA (CD235a) and CD71. These markers were similar across conditions (Supplemental Figure 2), indicating that enrichment did not alter the pace of erythroid differentiation. Furthermore, total hemoglobin normalized to cell expansion was slightly higher with HybHBB-tEPOR, though not significantly (2.87 for HybHBB-tEPOR compared with 1.85 and 2.20 mg/mL per 5 × 10⁶ cells for HybHBB and Mock, respectively; Figure 3D). In erythroid cells derived from healthy cord blood HSPCs, we quantified hemoglobin variants by HPLC and observed a normal distribution of HbF, HbA1, and HbA2 across all conditions (Figure 3E).

### Edited HSPCs retain progenitor function and engraft durably

Edited HSPCs retained colony-forming capacity across CFU-GEMM, CFU-GM, BFU-E, and CFU-E lineages, with total colony numbers of 149, 151, and 136 per 500 HSPCs for Mock, HybHBB, and HybHBB-tEPOR, respectively (Figure 3F).

To evaluate the engraftment capacity of engineered HSPCs, we transplanted Mock, HybHBB, and HybHBB-tEPOR CD34+ cells into NBSGW mice and analyzed recipients 17 weeks later. All three conditions supported robust human engraftment. Mean human CD45+ chimerism in bone marrow was 82% for Mock, 77% for HybHBB, and 59% for HybHBB-tEPOR (Figure 4A), with 54%, 44%, and 45% in spleen (Figure 4B) and 79%, 47%, and 55% in peripheral blood (Figure 4C). Molecular chimerism measured by ddPCR (h*CCRL2*/[h*CCRL2* + m*Rpp30*]) was concordant, at 96%, 90%, and 84% in bone marrow (Figure 4E) and 76%, 68%, and 57% in spleen (Figure 4G). HDR allele frequencies in the infused cell product were 55% for HybHBB and 48% for HybHBB-tEPOR (Figure 4D). In engrafted cells, HDR allele frequencies were 51% for HybHBB and 40% for HybHBB-tEPOR in bone marrow (Figure 4F) and 51% and 42% in spleen (Figure 4H), corresponding to 93% and 83% retention in bone marrow and 93% and 88% in spleen. Because human erythroid cells in immunodeficient mice are retained as immature precursors in marrow and cleared from circulation by murine phagocytes,^17^ we recovered bone marrow cells from transplanted mice and returned them to ex vivo erythroid differentiation. Under these conditions, HDR frequencies were maintained in both constructs through day 11 (61% for HybHBB and 55% for HybHBB-tEPOR in RBC medium; 62% and 50% in stem cell medium; Figure 4I-J), and HybHBB-tEPOR cells showed the greatest total fold expansion in RBC medium (517-fold at day 11, compared with 320-fold for HybHBB and 102-fold for Mock; Figure 4K-L).

**Figure 4.**
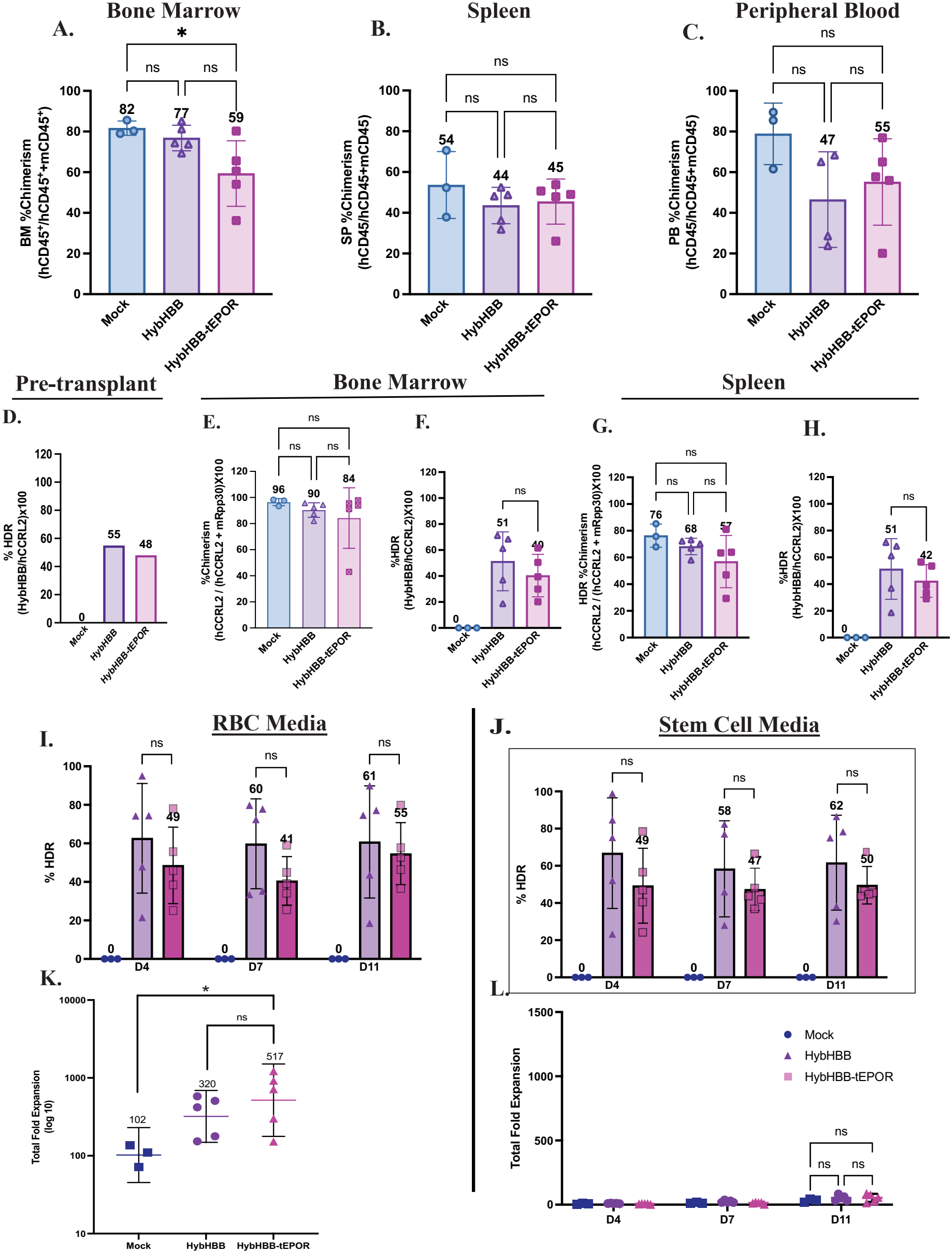
Edited HSPCs engraft in NBSGW mice and retain the HybHBB cassette in vivo. Human CD45+ chimerism 17 weeks after transplantation in (A) bone marrow, (B) spleen, and (C) peripheral blood. (D) HDR allele frequency (HybHBB/h*CCRL2* × 100) in the infused cell product before transplantation. Molecular chimerism (h*CCRL2*/[h*CCRL2* + m*Rpp30*] × 100) in (E) bone marrow and (G) spleen, with corresponding HDR allele frequencies (HybHBB/h*CCRL2* × 100) in (F) bone marrow and (H) spleen. HDR frequency at days 4, 7, and 11 of secondary culture of bone marrow–derived cells in (I) RBC medium and (J) stem cell medium, with total fold expansion in (K) RBC medium and (L) stem cell medium. Data are mean ± SD of n = 3 (Mock), 5 (HybHBB), and 5 (HybHBB-tEPOR) mice.

### Functional correction in patient-derived β-thalassemia HSPCs

To test translational activity, we applied the platform to patient-derived HSPCs representing three distinct β-thalassemia genotypes: CD41/42 (c.126_129delCTTT)/IVS-II-1 G>A (c.315+1G>A), IVS-II-654 C>T (c.316-197C>T)/−28 A>G (c.-78A>G), and homozygous IVS-II-654 C>T (Supplemental Figure 4). Following erythroid differentiation, HPLC showed restoration of adult hemoglobin in all three patients. In Patient 1 (CD41/42 / IVS-II-1 G>A), HbA1 increased from 6% in Mock to 82% with HybHBB and 50% with HybHBB-tEPOR (Figure 5A); in Patient 2 (IVS-II-654 C>T / −28 A>G), from 2% to 56% and 46% (Figure 5B); and in Patient 3 (homozygous IVS-II-654 C>T), from 8% to 67% and 45% (Figure 5C). In Patient 2, an RNP-only control remained at 2% HbA1, indicating that restoration requires the HybHBB donor cassette rather than nuclease activity alone. In each patient the rise in HbA1 was accompanied by a reciprocal reduction in the combined HbF and HbA2 fraction, consistent with replacement of the defective β-globin coding sequence.

**Figure 5.**
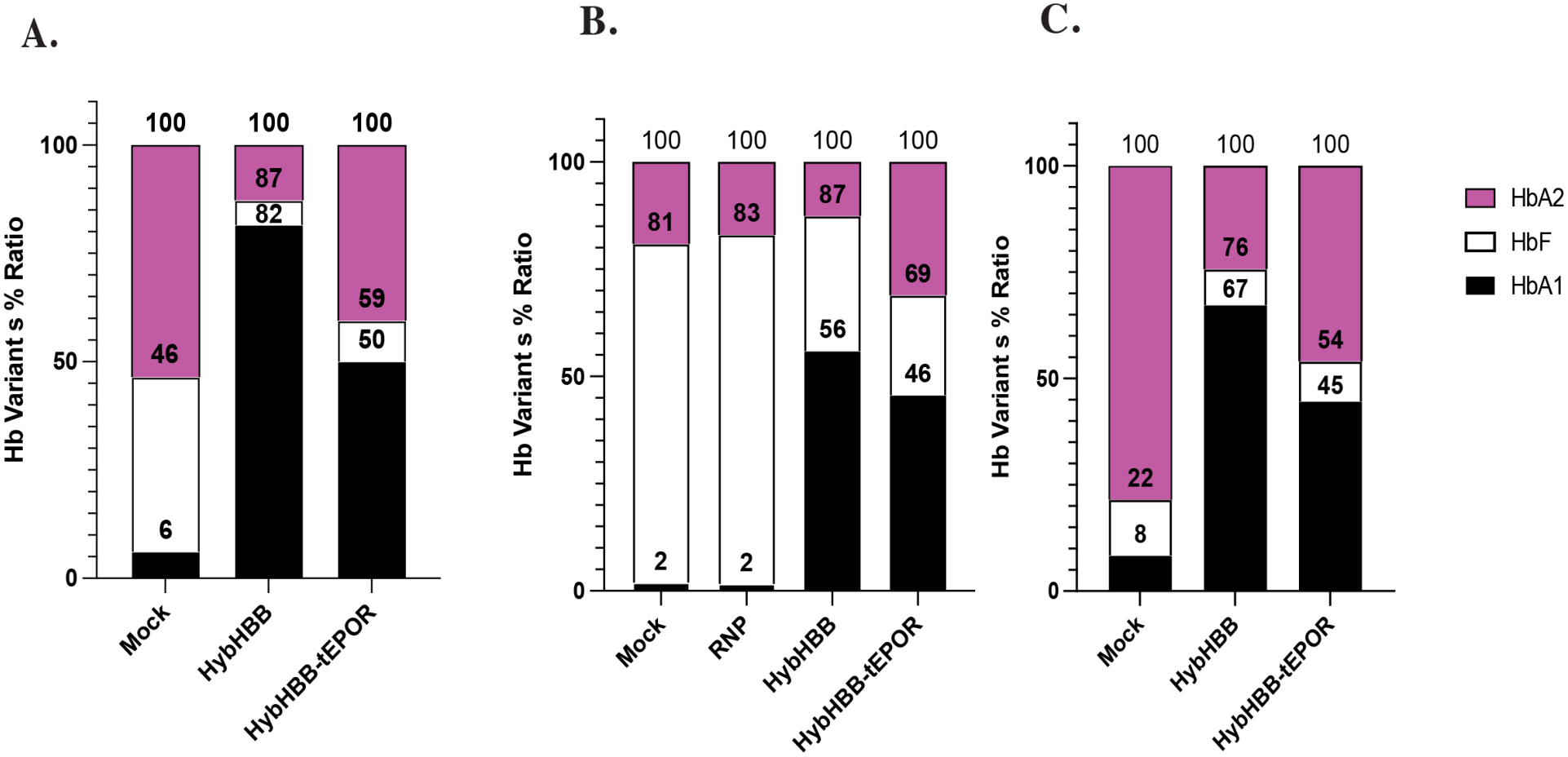
Restoration of adult hemoglobin in patient-derived β-thalassemia HSPCs. Hemoglobin variant distribution (HbA1, HbF, HbA2) by HPLC after erythroid differentiation of edited patient-derived CD34+ HSPCs. (A) Patient 1 (CD41/42 / IVS-II-1 G>A; β0/β0): HbA1 of 6%, 82%, and 50% for Mock, HybHBB, and HybHBB-tEPOR, respectively. (B) Patient 2 (IVS-II-654 C>T / −28 A>G; β0/β+), including an RNP-only control: HbA1 of 2%, 2%, 56%, and 46% for Mock, RNP, HybHBB, and HybHBB-tEPOR, respectively. (C) Patient 3 (homozygous IVS-II-654 C>T; β0/β0): HbA1 of 8%, 67%, and 45% for Mock, HybHBB, and HybHBB-tEPOR, respectively. Patient genotypes are detailed in Supplemental Figure 4.

### Transcriptional profiling of corrected patient-derived erythroid cells

To characterize the transcriptional state of corrected erythroid cells, we sequenced RNA from the same Patient 3 differentiation cultures used for hemoglobin analysis at days 4 and 11 (Supplemental Figure 5). Differentiation progressed comparably in all arms, and principal component analysis separated samples primarily by differentiation day (PC1, 85.7% of variance), with day-11 HybHBB-tEPOR cultures resolving along PC2 (7.5%). *EPOR* transcript was near baseline at day 4 (10.7 CPM) and rose to 14,985 CPM at day 11 in HybHBB-tEPOR cultures, accompanied by induction of the JAK2–STAT5 targets *CISH*, *SOCS2*, *SOCS3* and *OSM*, indicating that cassette expression is coupled to erythroid maturation. Gene-level *HBB* counts were reduced in both corrected arms (*HBB*/*HBD* 7.44 in Mock versus 3.30 and 2.03), whereas *HBD* was unchanged and the *HBA1*/*HBA2* ratio increased moderately only in HybHBB cultures; these changes reflect exclusion of cassette-derived transcripts from the *HBB* annotation rather than reduced β-globin output, as uncorrected cells showed abundant *HBB* transcript despite HbA1 of 8% by HPLC. A panel of 16 direct p53 target genes was induced at day 4 in both corrected arms (1.42- and 1.66-fold) and had returned to Mock levels by day 11 in HybHBB cultures (0.96-fold, P = 0.82), while remaining modestly elevated in HybHBB-tEPOR (1.65-fold). At day 11, HybHBB-tEPOR cultures additionally showed induction of genes conventionally classified as interferon-stimulated, together with ATF4 target genes. However, interferon-α, -β, -λ and -γ transcripts were undetectable in every sample, and IRF3- and NF-κB-dependent genes including *CXCL10*, *CCL5* and *IL1B* were unchanged or reduced.

## Discussion

Here we show efficient *HBB* gene replacement with CRISPR-Cas9/AAV6 at a baseline HDR frequency of 39%. Coupling this mutation-agnostic *HBB* replacement strategy to erythroid-selective expansion converts moderate initial editing into a highly enriched population of functionally corrected erythroid cells. In our system, HybHBB-tEPOR conferred a greater than 2-fold expansion advantage under EPO-containing conditions and an approximately 2-fold enrichment of edited alleles that persisted at reduced vector doses and was greatest at the lowest dose tested, reaching 2.8-fold and raising HDR frequencies from 19.5% to 51.0%, while edited HSPCs retained colony-forming capacity and supported multilineage human hematopoiesis in immunodeficient mice.

These findings address a recognized limitation of HDR-based HSC gene therapy: editing efficiencies measured ex vivo may substantially overestimate the contribution of edited long-term repopulating HSCs after transplantation. This limitation extends beyond SCD; in pyruvate kinase deficiency, for example, *PKLR* HDR editing in transplanted human HSPCs remained below 5% in vivo and was considered insufficient for a potential therapeutic application,^18^ while rhesus macaque studies demonstrated an approximately two-log decline in CRISPR/HDR-edited HSPC contribution by two months after transplantation, together with markedly reduced long-term clonal diversity.^19^ Rather than seeking to raise the fraction of edited HSCs further, which can be constrained by limited HDR in primitive cells and by DNA damage responses,^10,11^ our approach increases the contribution of edited cells to the erythroid compartment. This strategy extends earlier work by Luna et al. using tEPOR to enrich cells carrying an *HBB* transgene inserted at *HBA1*^12^ and α-globin insertion at *HBB* in α-thalassemia,^13^ by placing a replacement β-globin gene and tEPOR at the endogenous *HBB* locus. Because HybHBB replaces the coding sequence irrespective of the underlying variant, the same donor was active across three genetically distinct β-thalassemia samples and is, in principle, applicable to SCD.

That enrichment strengthens rather than weakens at low AAV6 doses is of practical importance. Lower vector doses are associated with reduced p53 stress-response activation,^11^ may better preserve HSC function, and would reduce manufacturing burden. Selection for edited erythroid cells may therefore partly compensate for lower initial HDR, although the extent to which this holds in long-term repopulating HSCs requires further study.

A further implication concerns conditioning. HSC gene therapy requires myeloablative conditioning, and busulfan remains standard despite toxicities that include infertility and potential genotoxicity. Conditioning intensity is governed chiefly by the degree of niche clearance required for durable engraftment, but it is also constrained by the fraction of corrected cells needed to shift the circulating red cell pool. In SCD, at least 20% donor myeloid chimerism is required to reverse the phenotype, a threshold that is low largely because corrected erythrocytes survive far longer in circulation than sickle erythrocytes.^20^ HybHBB-tEPOR acts directly on this relationship. By conferring an EPO-dependent expansion and allele-enrichment advantage within the erythroid compartment, it partially decouples the corrected fraction of circulating red cells from the corrected fraction of engrafted HSCs, so that a graft falling short of the conventional chimerism threshold could in principle still deliver a therapeutic fraction of HbA-expressing erythrocytes. This would position reduced-intensity conditioning as a design objective rather than a concession. This complements efforts to replace busulfan with non-genotoxic niche clearance such as anti-CD117 antibodies and antibody-drug conjugates^21,22^: those approaches reduce the toxicity of making space, whereas erythroid selection reduces the amount of space that must be made.^23^

Two observations bear on translation. First, HybHBB alleles persisted in engrafted human cells, at 51% (HybHBB) and 40% (HybHBB-tEPOR) in bone marrow 17 weeks after transplantation compared with 55% (HybHBB) and 48% (HybHBB-tEPOR) before transplantation (Figure 4D), whereas a previous *HBB* replacement study reported a decline from approximately 34% to 15%.^4^ This suggests that replacement can persist in repopulating cells with this design, and HybHBB-tEPOR conferred no engraftment or HDR advantage in vivo (bone marrow chimerism was lower than Mock, 59% vs 82%), consistent with action at the erythroid rather than the stem-cell level.

Second, in patient-derived HSPCs spanning three β-thalassemia genotypes, and three different donors increased HbA from 2–8% to as high as 82% after erythroid differentiation per genotype, n = 3, supporting the mutation-agnostic design.

Transcriptional profiling of corrected patient erythroid cells supports two conclusions. First, the editing-associated DNA-damage response was transient: direct p53 target genes were induced at day 4 in both corrected arms and had resolved by day 11 in cells carrying the correction cassette alone, consistent with the preserved colony-forming capacity and durable engraftment observed here. Second, cassette expression was coupled to erythroid maturation rather than constitutive, with *EPOR* transcript near baseline at day 4 and rising more than fiftyfold by day 11, restricting transgene expression to the compartment where selection is intended to act. Cells additionally expressing tEPOR retained a modest elevation of p53 and ATF4 target genes at day 11, together with induction of genes conventionally termed interferon-stimulated. No interferon transcript was detectable and IRF3- and NF-κB-dependent genes were unchanged or reduced, so this signature does not indicate interferon production or innate immune activation. Additionally, Le Goff et al showed that p53 is normally activated in maturing erythroid cells as ribosome production is switched off.^24^ The tEPOR arm also induced ATF4 target genes, which report strain on protein synthesis, so this signature may reflect the demands of continued EPO-driven growth rather than lasting DNA damage. Deriving from a single donor in technical duplicate, this interpretation remains to be tested.

There are some limitations to what these data establish. Editing behavior and erythroid enrichment were measured in vitro, and although the RBC medium was designed to mimic physiologic conditions, whether physiologic EPO levels drive comparable selection in vivo remains to be shown. Xenotransplantation into immunodeficient mice assesses engraftment and multilineage output but not therapeutic correction. Finally, correction of the sickling phenotype was not directly tested here and should be evaluated in SCD patient–derived cells.

In summary, coupling *HBB* replacement to erythroid selection shifts the optimization target from the fraction of edited stem cells to the erythroid output of each. Enrichment of 2.8-fold at an 8-fold lower AAV6 dose raises the prospect that a graft below the conventional chimerism threshold could still deliver a therapeutic fraction of HbA-expressing red cells, a premise testable in SCD patient–derived cells and under physiologic EPO in vivo.

## Acknowledgments

The authors thank Kyle Cromer, Associate Professor of Surgery, Division of Pediatric Surgery, and colleagues at the University of California, San Francisco for providing the patient samples, members of the Porteus lab for assisting with mouse necropsies, the Binns Cord Blood Program at Stanford University for providing cord blood–derived HSPCs, and the Stanford Institute for Stem Cell Biology and Regenerative Medicine FACS Core for providing access to flow cytometers. This work was supported by the American Society of Hematology (ASH HIP program, formerly known as ASH MHFA). N.A. was supported by ASH HIP, by the Propel Postdoctoral Scholars Program at Stanford University School of Medicine and by the Learners to Leaders in Urology, Nephrology, and Non-Cancer Hematology Program (LAUNCH; NIDDK Grant #DK139565). F.K.E. was supported by the Stanford Knight-Hennessy Scholarship, the Paul & Daisy Soros Fellowship for New Americans, and the Hertz Fellowship. M.P. was supported by the Sutardja Chuk Professorship in Definitive and Curative Medicine and the Laurie Kraus Lacob Translational Medicine endowment.

## Authorship

Contribution: N.A. and M.P. conceived and designed the study; N.A., H.T., I.V., LS and K.A. performed experiments and analyzed data; N.A., L.S., and S.S. designed the donor construct and AAV6 production; N.A., N.F.R., and F.K.E. performed the mouse experiments; and D.N. coordinated the delivery of cord blood HSPCs.

## Conflict-of-interest disclosure

M.P. is a founder, board member, and equity holder of Kamau Therapeutics; serves on the scientific advisory boards of Allogene Therapeutics, Dispatch Bio, OrthoBio, and Biogen; holds equity in CRISPR Therapeutics; and serves on the board of directors of Arbor Bio. S.S is employee of Retro Biosciences. The remaining authors declare no competing financial interests. Correspondence

## Data Sharing Statement

Supplemental data are available with the online version of this article. Other original data are available on request from the corresponding author.

## Supplemental Methods

### AAV6 vector design and production

Recombinant donor cassettes (HybHBB and HybHBB-tEPOR; Figure 1) were cloned from gBlock Gene Fragments (IDT) by restriction enzyme digestion or with Hifi Gibson Assembly Master Mix (New England Biolabs), according to the manufacturers’ instructions, into a pAAV-MCS plasmid (Agilent Technologies) carrying AAV2-derived inverted terminal repeats. AAV6 vectors were produced in house or purchased from PackGene Biotech. For in-house production, HEK293T cells were seeded at 10–12 × 10⁶ cells per dish across ten 15-cm dishes, cultured for 24–48 hours, and transfected by standard polyethylenimine transfection with 6 µg of ITR-containing plasmid and 22 µg of pDGM6 packaging plasmid. After 48–72 hours, vectors were harvested and purified with an AAVpro purification kit (Takara Bio) according to the manufacturer’s instructions. Vector titers were determined by ddPCR with primers and probe targeting the AAV2 inverted terminal repeats^25^ and are expressed as vector genomes per microliter.

### Total hemoglobin quantification

RBCs from the 14-day differentiation were harvested, washed with Dulbecco phosphate-buffered saline (Cytiva or Corning), and lysed with ACK lysis buffer (Gibco or STEMCELL Technologies). Lysates were centrifuged at 12,000g for 15 minutes at 4 °C and the supernatants collected. Supernatants and the provided standards were mixed with Drabkin’s reagent (Ethos Biosciences) and incubated for 15 minutes at room temperature. Absorbance was recorded at 540 nm and hemoglobin concentrations were determined from the standard curve according to the manufacturer’s instructions.

### HPLC analysis of hemoglobin variants

Samples were washed with Dulbecco phosphate-buffered saline (Corning) and resuspended in mobile phases A and B at a ratio of 85:15. RBCs were lysed by freeze–thaw cycles on dry ice, and samples were centrifuged at 12,000g for 15 minutes at 4 °C. Then, 80–100 µL of supernatant was collected and analyzed on a SmartLife LC cation-exchange HPLC system (PolyLC) equipped with a PolyCAT A column (35 × 4.6 mm, 3 µm, 1,500 Å; PolyLC), fitted with a 415-nm LED detector and operated with Clarity chromatography software. Mobile phase A consisted of 20 mM Bis-Tris and 2 mM KCN (pH 6.94) and mobile phase B of 20 mM Bis-Tris, 2 mM KCN, and 200 mM NaCl (pH 6.55), at a flow rate of 1.5 mL/min. Before each analysis, the column was washed several times under the initial mobile phase conditions (85:15 A:B). A hemoglobin control (AFSC variants, Trinity Biotech) was analyzed beforehand to confirm retention times and peak resolution. Samples were introduced by manual injection of 50–80 µL into the loop at room temperature and run for approximately 4 minutes. Hemoglobin species were assigned by comparing sample retention times and peaks with those of the control, and the peak area of each species was expressed as a percentage of the total integrated hemoglobin peak area.

### Flow cytometry panel

Cells were stained in a single 13-color panel for simultaneous assessment of human engraftment, lineage output, primitive HSPC subsets, and erythroid differentiation. Viability was assessed with Zombie NIR. Murine cells were identified with anti-mouse CD45 and TER-119, and human cells with anti-human CD45, permitting calculation of human chimerism as hCD45+/(hCD45+ + mCD45+). Lineage output was assessed with CD33 (myeloid), CD19 (B cell), and CD3 (T cell); primitive subsets with CD34, CD38, CD45RA, and CD90; and erythroid differentiation with CD235a (glycophorin A) and CD71. Antibody clones, fluorophores, excitation lasers, and catalog numbers are listed in Supplemental Table 2. Samples were acquired and sorted on a BD FACSDiscover S8 Cell Sorter (BD Biosciences) equipped with ultraviolet (349 nm), violet (405 nm), blue (488 nm), yellow-green (561 nm), and red (637 nm) lasers, and spectral data were unmixed in BD FACSChorus software using single-stained reference controls.

### Genomic DNA preparation

Cells were collected and genomic DNA was extracted with QuickExtract DNA extraction solution (Biosearch Technologies) according to the manufacturer’s instructions.

### Detection of *CDKN1A* (p21) mRNA by RT-ddPCR

p21 transcript was quantified essentially as described by Xu et al.^11^ Total RNA was extracted from cell pellets 24 hours after editing with the RNeasy Micro Kit (Qiagen) and reverse-transcribed with iScript Reverse Transcription Supermix (Bio-Rad). cDNA was analyzed by duplex droplet digital PCR with PrimeTime assays (primers and hydrolysis probe; Integrated DNA Technologies) for human *CDKN1A* (FAM) and *TBP* (HEX) in the same reaction, using ddPCR Supermix for Probes (no dUTP) on the QX200 Droplet Digital PCR System (Bio-Rad) according to the manufacturer’s instructions. Cycling conditions were 95 °C for 10 minutes; 45 cycles of 94 °C for 30 seconds and 60 °C for 1 minute (2 °C/s ramp); and 98 °C for 10 minutes. *CDKN1A* concentration was normalized to *TBP* in the same reaction and is reported as fold change relative to Mock cells from the same donor.

Patient-derived HSPCs. Patient-derived CD34+ HSPCs representing three β-thalassemia genotypes — CD41/42 (c.126_129delCTTT)/IVS-II-1 G>A (c.315+1G>A), IVS-II-654 C>T (c.316-197C>T)/−28 A>G (c.-78A>G), and homozygous IVS-II-654 C>T (Supplemental Figure 4) — were donated by Kyle Cromer, Associate Professor of Surgery, Division of Pediatric Surgery, and colleagues at the University of California, San Francisco.

### Erythroid differentiation and expansion

After editing, CD34+ HSPCs assigned to the red blood cell (RBC) condition underwent 14 days of in vitro erythroid differentiation in supplemented StemSpan SFEM II medium.^16^ In the first phase (days 1–6), cells were cultured at 1 × 10⁵ cells/mL in SFEM II supplemented with 100 U/mL penicillin-streptomycin, 10 ng/mL SCF (PeproTech), 1 ng/mL IL-3 (PeproTech), 3 U/mL EPO (eBioscience), 200 µg/mL transferrin (Sigma-Aldrich), 3% heat-inactivated human serum (Sigma-Aldrich or Thermo Fisher Scientific), 2% human plasma (isolated from umbilical cord blood provided by the Stanford Binns Cord Blood Program), 10 µg/mL insulin (Sigma-Aldrich), and 3 U/mL heparin (Sigma-Aldrich). In the second phase (days 7–10), cells were maintained at 1 × 10⁵ cells/mL with IL-3 omitted. In the third phase (days 11–14), cells were cultured at 1 × 10⁶ cells/mL and transferrin was increased to 1 mg/mL. CD34+ HSPCs assigned to the SFEM condition were maintained in parallel for 14 days in SFEM II medium supplemented with the cytokine cocktail described above.

---

**Supplemental Figure 1.**
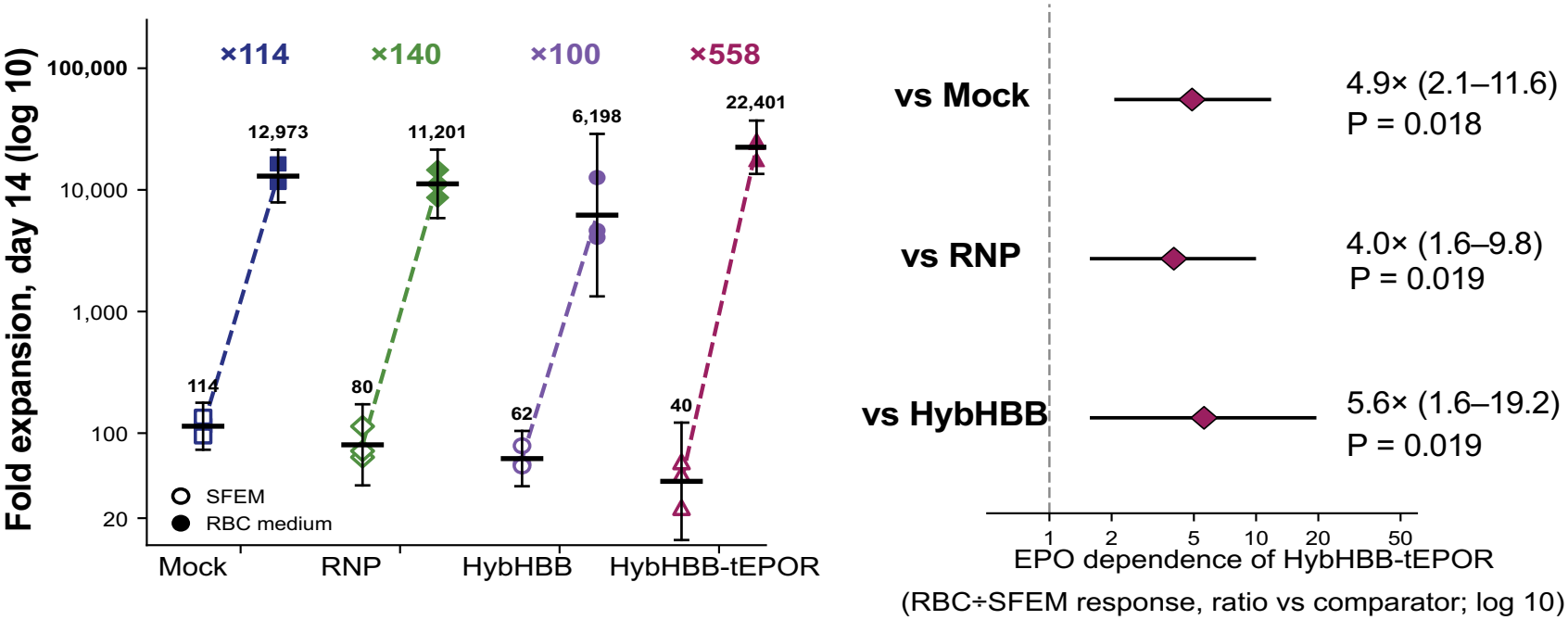
Time course of HDR at the *HBB* locus. HDR frequency measured at days 1, 4, 7, and 11 after editing at an MOI of 2,500 vg/cell in Mock, RNP-only, HybHBB, and HybHBB-tEPOR conditions. Data are mean ± SD of 4 independent cord blood donors.

**Supplemental Figure 2.**
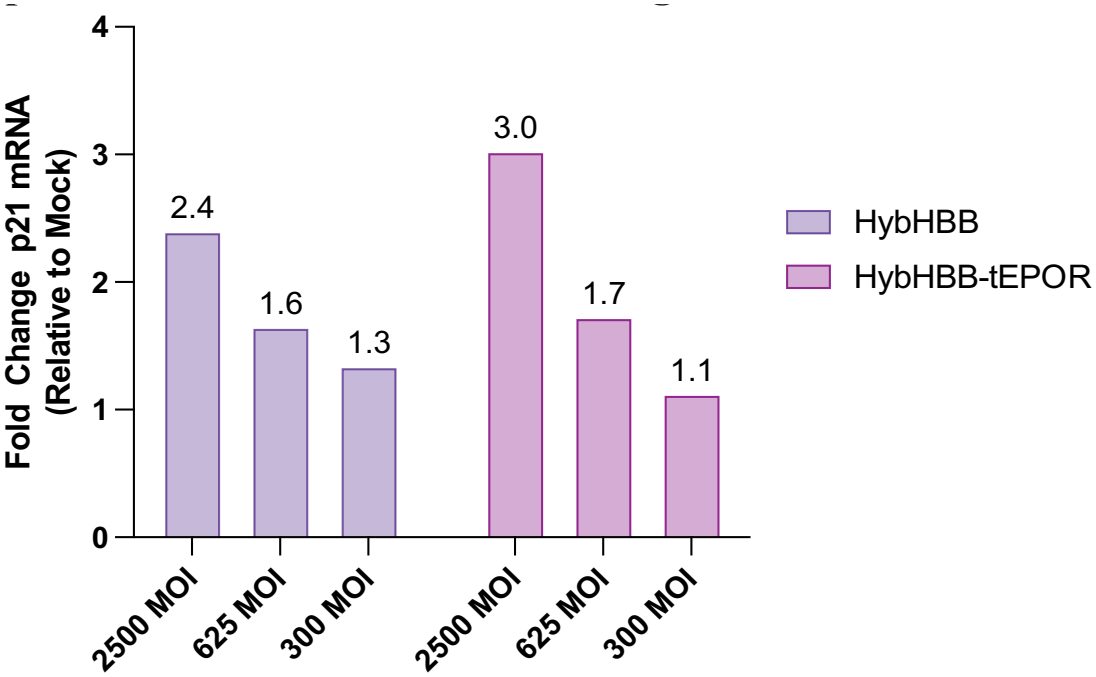
EPO dependence of the HybHBB-tEPOR expansion advantage. (Left) Day-14 fold expansion in RBC differentiation medium and in SFEM stem cell medium for Mock, RNP-only, HybHBB, and HybHBB-tEPOR conditions, with the RBC/SFEM ratio above each pair (Mock ×114, RNP ×140, HybHBB ×100, HybHBB-tEPOR ×558). (Right) EPO dependence of the HybHBB-tEPOR response, expressed as the ratio of its RBC/SFEM response to that of each comparator: 4.9-fold (95% CI, 2.1-11.6; Holm P = 0.018) versus Mock, 4.0-fold (95% CI, 1.6-9.8; Holm P = 0.019) versus RNP, and 5.6-fold (95% CI, 1.6-19.2; Holm P = 0.019) versus HybHBB.

**Supplemental Figure 3.**
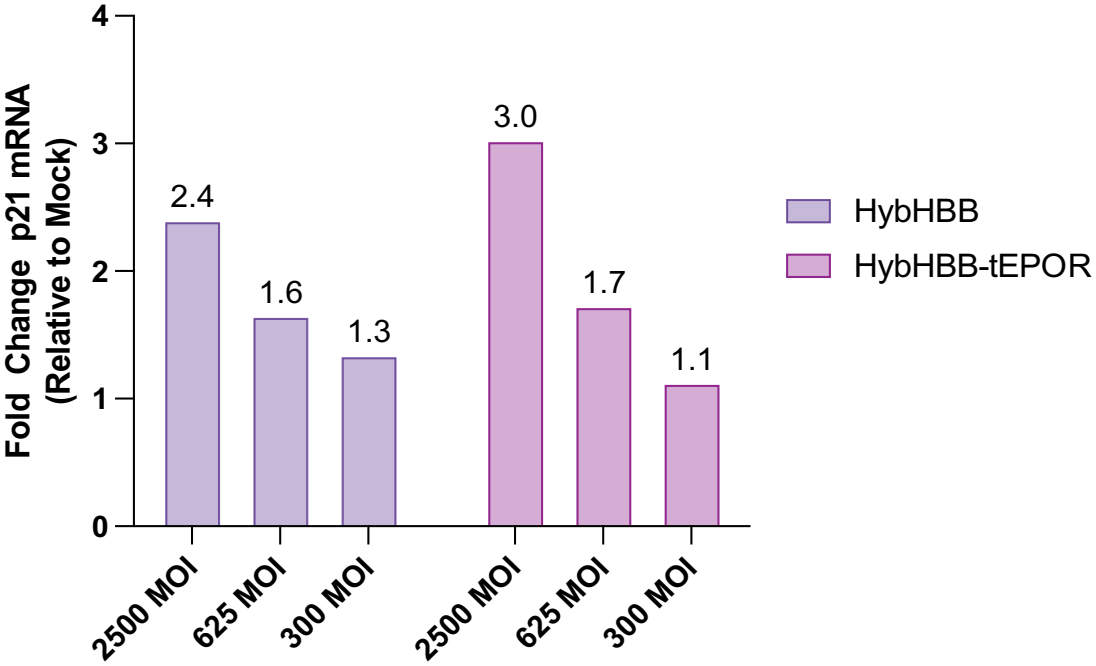
p21 induction 24 hours after editing across AAV6 doses. *CDKN1A* (p21) mRNA fold change relative to Mock, measured 24 hours after editing in HybHBB and HybHBB-tEPOR conditions at MOI 2,500, 625, and 300. Induction fell from 2.4-fold (HybHBB) and 3.0-fold (HybHBB-tEPOR) at MOI 2,500 to 1.6-fold and 1.7-fold at MOI 625, and to 1.3-fold and 1.1-fold at MOI 300.

**Supplemental Figure 4.**
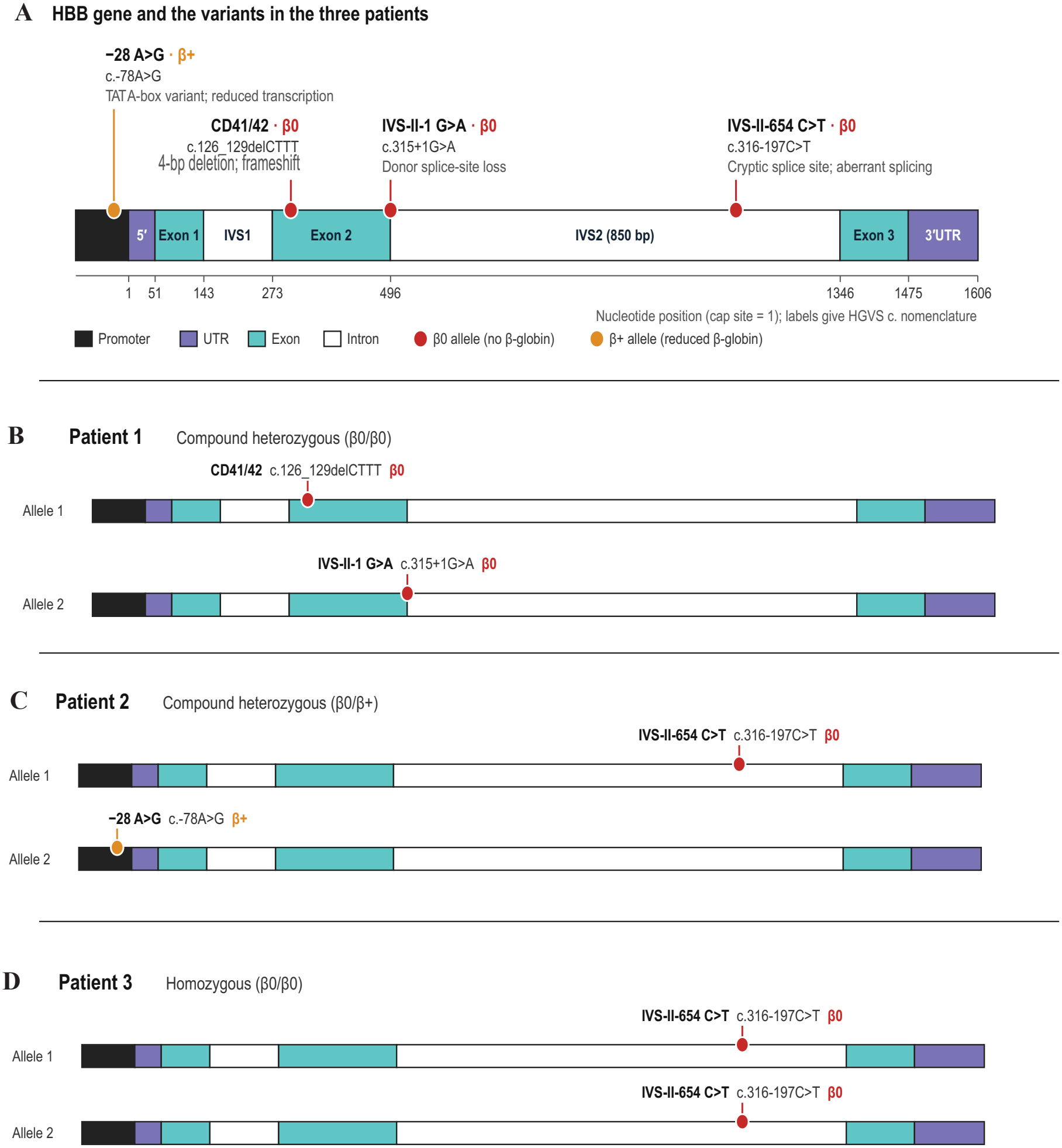
H*B*B variants carried by the three β-thalassemia donors. (A) Schematic of the *HBB* locus showing the four variants present across the three donors: −28 A>G (c.-78A>G), a β+ TATA-box variant causing reduced transcription; CD41/42 (c.126_129delCTTT), a β0 4-bp frameshift deletion; IVS-II-1 G>A (c.315+1G>A), a β0 donor splice-site loss; and IVS-II-654 C>T (c.316-197C>T), a β0 cryptic splice-site variant causing aberrant splicing. Nucleotide positions are numbered from the cap site and labels give HGVS c. nomenclature. (B) Patient 1, compound heterozygous β0/β0: CD41/42 (c.126_129delCTTT) and IVS-II-1 G>A (c.315+1G>A). (C) Patient 2, compound heterozygous β0/β+: IVS-II-654 C>T (c.316-197C>T) and −28 A>G (c.-78A>G). (D) Patient 3, homozygous β0/β0: IVS-II-654 C>T (c.316-197C>T) on both alleles. Allele order is arbitrary. IVS-II-654 C>T and c.316-197C>T are legacy and HGVS names for the same variant.

**Supplemental Figure 5.**
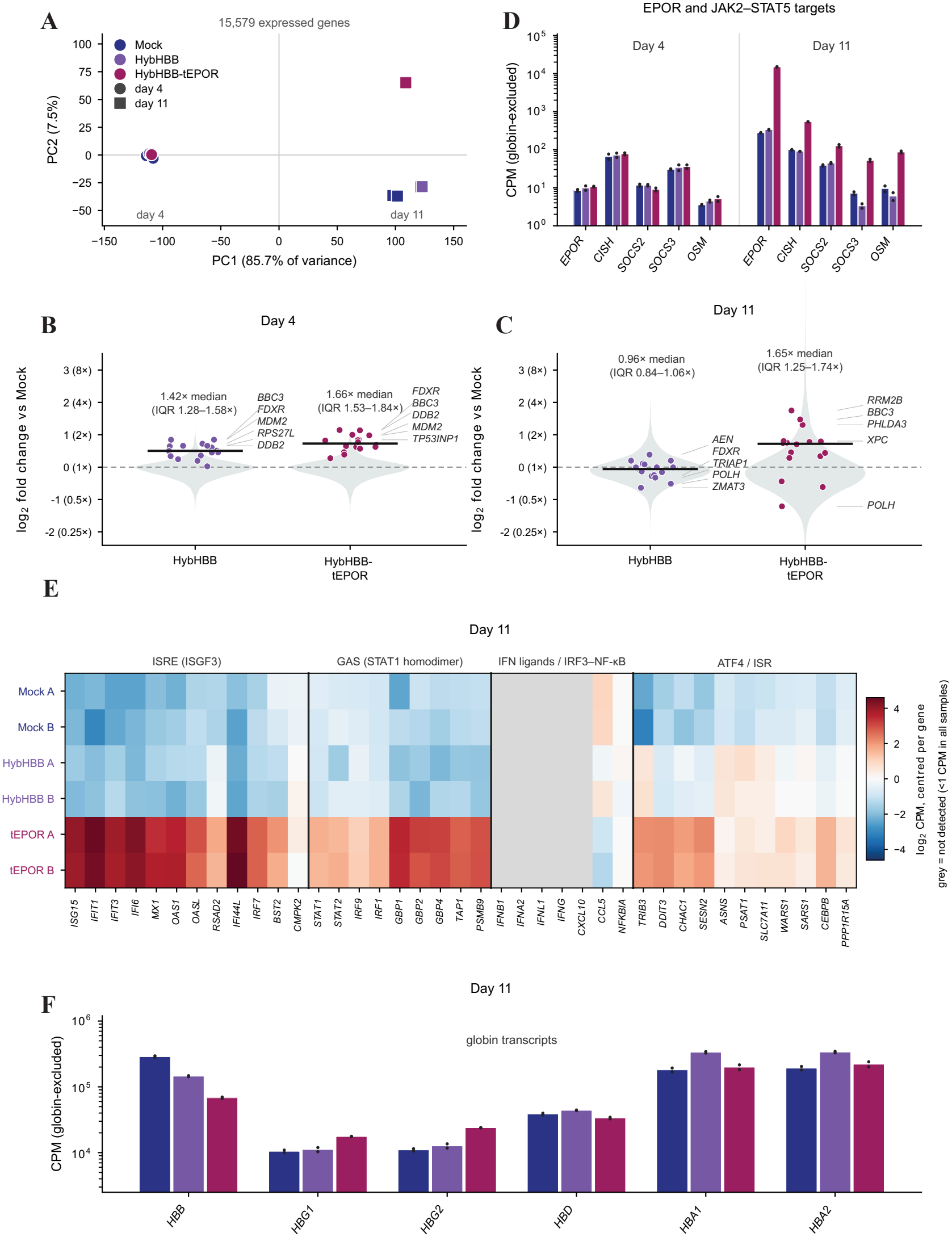
Transcriptional profiling of edited patient-derived erythroid cells. RNA sequencing of Mock, HybHBB and HybHBB-tEPOR cultures from Patient 3 at days 4 and 11 of erythroid differentiation; two libraries per condition and time point, from the same differentiation cultures used for HPLC. Counts per million (CPM) were computed after exclusion of globin transcripts from the normalisation denominator, which account for 34.6– 47.8% of assigned reads at day 11; globin CPM values are therefore expressed relative to non-globin reads and are not percentages of total reads. (A) Principal component analysis of log₂ CPM across 15,579 expressed genes. PC1 (85.7% of variance) separates day 4 from day 11 and corresponds to erythroid differentiation stage, with terminal erythroid genes (*AHSP*, *SLC4A1*, *ALAS2*, *GYPA*) loading positively and residual non-erythroid lineage markers negatively; PC2 (7.5%) separates day-11 HybHBB-tEPOR from all other samples. Component sign is arbitrary. (B, C) Expression of 16 direct p53 target genes at day 4 (B) and day 11 (C), as log₂ fold change relative to Mock of the same time point. Each point is one gene, the black bar is the panel median and the grey violin the distribution of all expressed genes; the five largest-magnitude genes per condition are labelled. The panel was induced at day 4 in both corrected arms (HybHBB 1.42-fold, P = 8.5 × 10⁻¹⁰; HybHBB-tEPOR 1.66-fold, P= 3.3 × 10⁻¹¹; all 16 genes increased) and had returned to Mock levels at day 11 in HybHBB cultures (0.96-fold, P = 0.82), remaining moderately elevated in HybHBB-tEPOR (1.65-fold, P = 4.6 × 10⁻⁴). *CDKN1A* (p21) was excluded from the panel because it also responds to ATF4/CHOP, STAT1, TGF-β and differentiation-arrest signalling; its inclusion does not materially change the result (day-11 HybHBB-tEPOR median 1.67-fold). (D) *EPOR* transcript and JAK2–STAT5 target genes (*CISH*, *SOCS2*, *SOCS3*, *OSM*) at days 4 and 11; bars are the mean of two libraries, points individual libraries. *EPOR* was 10.7 CPM at day 4 and 14,985 CPM at day 11 in HybHBB-tEPOR cultures (53.6-fold over Mock), with concordant induction of *CISH* (5.5-fold), *SOCS2* (3.3-fold), *SOCS3* (7.3-fold) and *OSM* (16.9-fold). (E) Interferon-stimulated and stress-response genes at day 11, grouped by promoter element and pathway: ISRE-driven (ISGF3) and GAS-driven (STAT1 homodimer) interferon-stimulated genes; interferon ligands together with IRF3- and NF-κB-dependent genes; and ATF4 target genes of the integrated stress response. Values are log₂ CPM centred on the mean of the six day-11 libraries for each gene; genes below 1 CPM in all samples are shown in grey. Relative to Mock, HybHBB-tEPOR cultures showed induction of ISRE-driven genes (P = 5.8 × 10⁻⁹), GAS-driven genes (P = 3.5 × 10⁻⁷) and ATF4 targets (P = 7.3 × 10⁻⁸); HybHBB cultures showed induction of ATF4 targets (P = 5.1 × 10⁻⁸), a smaller change in ISRE-driven genes (P = 0.013) and no change in GAS-driven genes (P = 0.21). Interferon-α, -β, -λ and -γ transcripts were undetectable in all samples and *CXCL10*, *CCL5*, *NFKBIA* and *IL1B* were unchanged or reduced; induction of this gene set therefore does not indicate interferon signalling. (F) Globin transcripts at day 11; bars are the mean of two libraries, points individual libraries. *HBB* was reduced in corrected cultures (*HBB*/*HBD* 7.44 in Mock versus 3.30 in HybHBB and 2.03 in HybHBB-tEPOR) while *HBD* was unchanged, and the *HBA1*/*HBA2* ratio moderately increased in HybHBB cultures only (0.942 in Mock versus 0.992 in HybHBB and 0.901 in HybHBB-tEPOR). Gene-set comparisons are two-sided Mann-Whitney U tests of set members against all other expressed genes. Libraries are technical replicates of a single donor; all analyses are descriptive.

**Supplemental Table 1.**
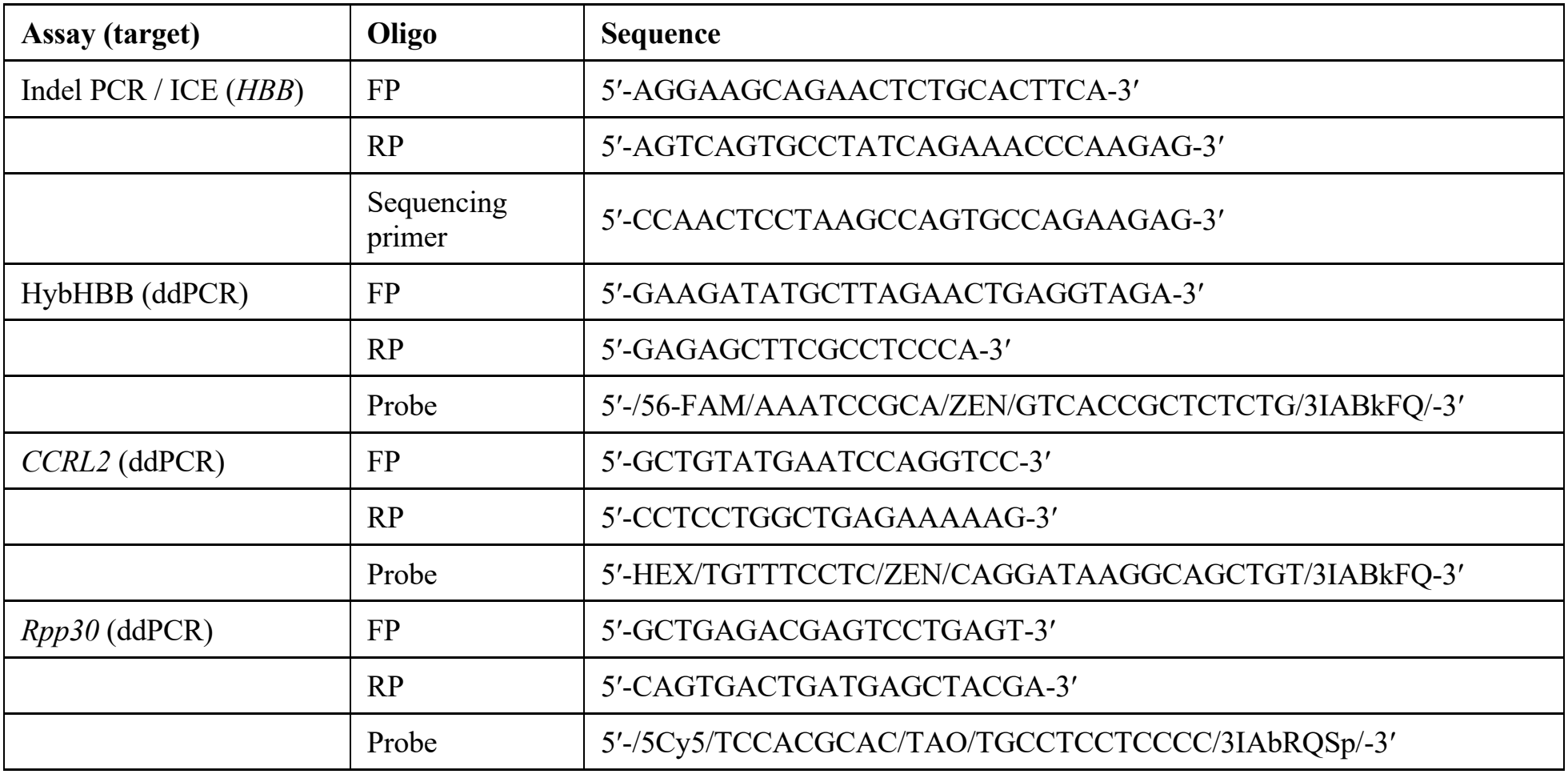
Primers and probes used for indel and ddPCR analyses.

**Supplemental Table 2.** Flow cytometry antibody panel.

| **Marker** | **Clone** | **Fluorophore** | **Excitation laser (nm)** | **Vendor** | **Catalog no.** |
|---|---|---|---|---|---|
| Viability | N/A | Zombie NIR | Red / far-red | BioLegend | 423105; 423106 |
| mCD45 | 30-F11 | PerCP | 488 | BioLegend | 103129; 103130 |
| mTER-119 | TER-119 | Pacific Blue | 405 | BioLegend | 116231; 116232 |
| hCD45 | HI30 | Spark UV 387 | 349 (UV) | BioLegend | 304085; 304086 |
| hCD34 | 561 | BV605 | 405 | BioLegend | 343629; 343630 |
| hCD33 | P67.6 | BV711 | 405 | BioLegend | 366623; 366624 |
| hCD19 | HIB19 | StarBright UV795 | 349 (UV) | BioLegend | 302255; 302253 |
| hCD3 | OKT3 | PE-Cy7 | 561 | BioLegend | 317333; 317334 |
| hCD71 | CY1G4 | BV650 | 637 | BioLegend | 334115; 334116 |
| hCD235a (glycophorin A) | HI264 | PE/Dazzle 594 | 488 | BioLegend | 349120; 349119 |
| hCD38 | HB-7 | APC | 637 | BioLegend | 356605; 356606 |
| hCD45RA | HI100 | Spark PLUS V475 | 405 | BioLegend | 304194 |
| hCD90 | 5E10 | BV510 | 405 | BioLegend | 328125; 328126 |

